# Sex-specific effects of antibiotics on uropathogenic *E. coli* and immunity in urinary tract infection

**DOI:** 10.64898/2026.12.14.773821

**Authors:** Ariana Costas, Lachlan Chisholm, Jana Grolimund, Hanna Schagerlund, Laura Ramirez Finn, Ariane Amoura, Imane El Meouche, Bill Söderström, Molly A Ingersoll

## Abstract

Treatment failure is a common outcome for women and men who suffer from urinary tract infection (UTI), although it is not always known why treatment fails. Treatment failure can be driven by diverse bacterial mechanisms of antibiotic non-response, which encompass genetic resistance, or the less-well understood mechanisms of tolerance and persistence. Indeed, while resistance mechanisms are relatively well characterised, whether and how tolerance and persistence, collectively known as recalcitrance to distinguish them from genetic resistance, contribute to treatment failure of UTI remains poorly understood. To determine whether tolerance and persistence impact UTI, we assessed bacterial replication and survival in a mouse model, treating infected female and male C57BL/6 mice with diverse antibiotics commonly used to treat UTI. Using a uropathogenic *Escherichia coli* (UPEC) reporter strain that distinguishes between replicating and non-replicating bacteria, we found that fosfomycin, ciprofloxacin, and trimethoprim-sulfamethoxazole varied in their capacity to eradicate UPEC from female or male bladders. We observed that in both sexes, bacteria were not replicating following treatment, regardless of the antibiotic used, whereas UPEC were predominantly replicating in control-treated animals. Interestingly, fosfomycin had a sex-specific impact of reducing immune cell infiltration only in female mice. We used high-resolution imaging of UPEC-infected urothelial cells treated with these antibiotics to assess bacterial killing at a single-cell resolution. All three antibiotics failed to eradicate UPEC inside urothelial cells, although we observed antibiotic entering the cell. Our data suggest that tolerance or persistence are mechanisms of bacterial escape of antibiotic killing, potentially leading to treatment failure in UTI. This study highlights the need to better understand the molecular mechanisms driving all mechanisms of bacterial non-response to antibiotics between the sexes to improve bacterial eradication and minimise recurrent infection.

## Introduction

The discovery of antibiotics revolutionized how we treat bacterial infections, however, treatment failure has recently become an increasingly common outcome. This is especially apparent in urinary tract infections (UTI) because uropathogens are steadily becoming multi-drug resistant^1,2^. Notably, many uropathogens are recognised by the World Health Organization as urgently needing new therapeutic approaches^3^. Treatment failure in UTI is often defined as requiring a second antibiotic within a month of an initial prescription and occurs in approximately 16% of women and in up to 25% of men, depending on the initial antibiotic prescribed^4–6^.

Importantly, while antibiotic resistance contributes to treatment failure in women and men^4–6^, sometimes treatment failure occurs even when the infecting strain is sensitive to the prescribed antibiotic. Antibiotic resistance is a well-defined mechanism of antibiotic non-response, in which bacteria encode genes that support or enable their survival and growth in the presence of antibiotics^7^. However, there are other mechanisms of antibiotic non-response, in which bacteria do not have genetic determinants of resistance, yet a population or subpopulation can survive exposure to bactericidal antibiotics without growth. These mechanisms are known as tolerance and persistence, respectively, and collectively, as recalcitrance^8^. Tolerance, which affects an entire bacterial population, is when bacteria are killed more slowly by antibiotics, whereas persistence refers to a sub-population of bacteria that survives antibiotic killing while the remainder of the population is eliminated^8^.

Treatment failure can be modelled experimentally. In UTI mouse models, antibiotics of various classes and modes of action fail to eliminate UPEC from the tissue, including bacteria in quiescent intracellular reservoirs that form during infection^9–11^. When bacteria are susceptible to antibiotics, treatment failure and subsequent recurrent UTI are not due to resistance, but likely reflect several factors, such as sequestration from antibiotics or tolerance or persistence mechanisms^7^. In a female CBA/J mouse UTI model using a UPEC reporter strain, which distinguishes replicating from non-replicating bacteria, antibiotic treatment with distinct classes of antibiotics leads to enrichment of non-replicating UPEC in the bladder^9^. The urothelium is a highly impermeable barrier that could limit antibiotic penetration. However, antibiotic treatment in permeabilised bladders infected *in vivo* also fails to eradicate UPEC, leaving a surviving non-replicative population^9^. These bacteria do not acquire resistance *in vivo*^9^, suggesting other mechanism(s) of antibiotic non-response protect bacteria from killing.

Tolerance and persistence are poorly understood *in vivo*. Additionally, the few studies that have addressed these mechanisms in UTI have only been performed in female mice. Thus, sex as a biological variable may impact tolerance or persistence mechanisms in the bladder. This is an important consideration because UTI are profoundly sex biased. Women are substantially more at risk of contracting UTI and experiencing recurrence, whereas in men, these infections tend to become chronic with involvement beyond the bladder, such as infectious prostatitis, further complicating treatment^12–14^. Indeed, there is limited understanding of the impact of biological sex on antibiotic resistance, in general. In the context of UTI, a single study reports no sex-specific resistance patterns in antibiotic susceptibility among UPEC isolated from women and men^15^, however, this does not fully answer the question of how biological sex may impact treatment failure.

Thus, to better understand the impact of sex on bacterial antibiotic recalcitrance and the host immune response in UTI, we tested antibiotic therapy in a female and male UTI model^16^. Importantly, sexually dimorphic outcomes to UTI, including recurrence or chronicity, observed in the clinic, can be recapitulated in mice. For example, female C57BL/6 mice can clear infection spontaneously without antibiotic intervention, whereas male C57BL/6 mice remain chronically infected as a consequence of an inadequate immune response^17^. We treated infected mice of both sexes with fosfomycin, trimethoprim-sulfamethoxazole, or ciprofloxacin, three different classes of first- or second-line antibiotics for UTI^18^. We observed that antibiotics reduced bacterial burden differently in female and male mice, yet bacteria that remained in the tissue were predominately non-replicating in both sexes. We found one antibiotic, fosfomycin, also reduced immune cell infiltration only into the bladders of female mice, which would be expected to impact infection outcome. To address questions of bacterial survival and antibiotic permeability, we used an *in vitro* 2D urothelial infection model to monitor UPEC replication during treatment with fosfomycin, trimethoprim-sulfamethoxazole, or ciprofloxacin. Despite direct prolonged contact with infected cells, antibiotics still failed to completely eradicate UPEC from urothelial monolayers. Thus, there are sex-dependent differences in the efficacy and immunological impact of antibiotics used to treat UTI, and UPEC can persist in a non-replicating state in the face of antibiotic exposure, potentially contributing to incomplete bacterial eradication and ultimately, treatment failure in patients.

## Results

### Bacteria become non-replicating in female and male mice following antibiotic treatment

As the incidence of UTI, host response, and antibiotics used to treat UTI are distinct between the sexes^17–19^, the bacterial response to antibiotics may also be sexually dimorphic. To test this idea, we assessed UPEC burden in female and male mice following antibiotic treatment. Mice were infected with 10^7^ colony-forming units (CFU) of UTI89-TM, a reporter strain that distinguishes between replicating and non-replicating bacteria, and were subsequently treated 24 hours post-infection (PI) for 24 hours with fosfomycin, 24 hours or 5 days with trimethoprim-sulfamethoxazole, or 48 hours with ciprofloxacin, dosing that reflects clinical practices (**Fig 1A**)^9,18^. Four hours prior to sacrifice, all mice were given anhydrotetracycline (ATC) to induce the UTI89-TM replication reporter (**Fig 1A**).

**Figure 1.**
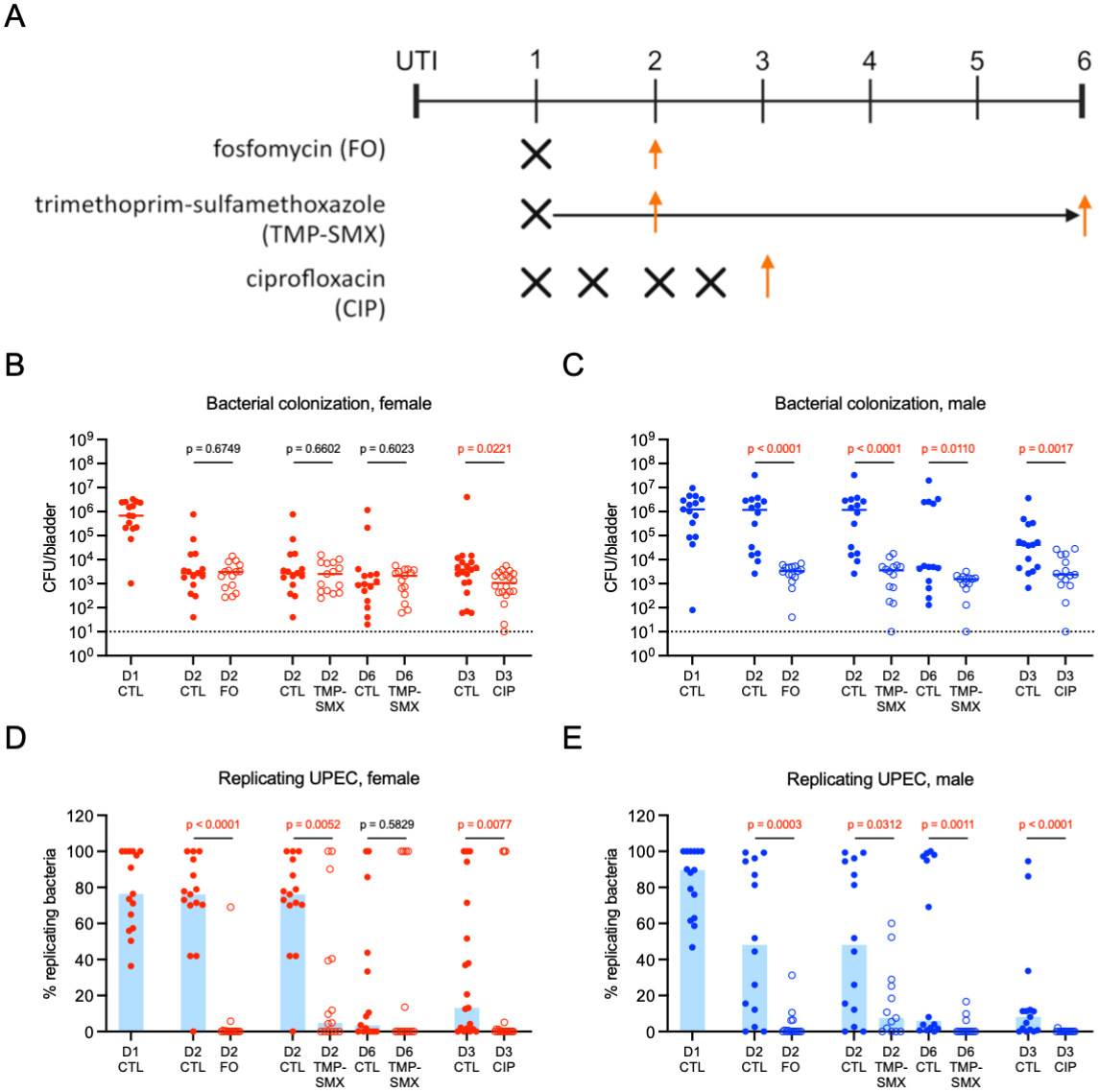
Bacteria are not replicating after antibiotic treatment in female and male mice. (**A**-**E**) Six-week-old female and male C57BL/6 mice were infected with 10^7^ CFU of UTI89-TM and treated 24 hours post-infection with fosfomycin (FO, single oral dose), trimethoprim-sulfamethoxazole (TMP-SMX, 1 or 5 days in the drinking water), or ciprofloxacin (CIP, 4 intraperitoneal injections spaced every 12 hours over 2 days). Four hours before sacrifice, all mice were injected with anhydrotetracycline (ATC). Control animals received the same volume of water or PBS as their antibiotic-treated counterparts. A cohort of TMP-SMX-treated mice were injected with ATC 24 hours after the start of antibiotics and sacrificed 4 hours later. **(A**) Schematic of experimental design. X indicates antibiotic treatment and orange arrows indicate ATC injection 4 hours before sacrifice. (**B**-**C**) Graphs show total bacterial burden in (**B**) female and (**C**) male C57BL/6 mouse bladders at indicated timepoints post-infection (D - day). (**D**-**E**) Graphs show bacteria replicating of a percentage of total bacterial counts shown in (**B**-**C**) in (**D**) female and (**E**) male C57BL/6 mouse bladders at indicated timepoints. Data are pooled from 3-4 experiments, n = 4-5 mice/group in each experiment. Red - female, blue - male, closed circles - control groups, open circles - antibiotic-treated groups, each dot is one mouse, the dotted line represents the limit of detection (LOD). The same control animals are shown for day 2 for fosfomycin and trimethoprim-sulfamethoxazole-treated mice as experiments testing both treatments were performed in parallel. Statistical significance was determined using non-parametric Mann-Whitney tests comparing antibiotic-treated to control-treated mice. Statistically significant *p*-values (<0.05) are in red, and all comparisons made are shown.

In female mice, total UPEC burden in the bladder was not significantly different after the single dose of fosfomycin or 1 or 5 days of trimethoprim-sulfamethoxazole treatment compared to control groups (**Fig 1B**). However, bacterial burden in ciprofloxacin-treated female mice was significantly reduced compared to control-treated mice (**Fig 1B**). In male C57BL/6 mice, all three antibiotics significantly reduced total bladder bacterial burden compared to control-treated mice (**Fig 1C**). Of note, female control mice already had much lower CFU at each time point measured than male mice (**Fig 1B, C**), likely reflective of their stronger innate immune response and better resolution kinetics compared to male C57BL/6 mice^17^. Thus, in female mice, antibiotics were unable to reduce bacterial burden beyond that mediated by the host response, whereas in male mice, bacterial burden was reduced only in the context of antibiotics.

We next investigated the bacterial response to antibiotics by assessing whether UPEC were replicating or not *in vivo* after antibiotic treatment. Female mice treated with fosfomycin, ciprofloxacin, or trimethoprim-sulfamethoxazole had a significantly lower percentage of replicating bacteria compared to control-treated mice after 24 (fosfomycin, trimethoprim-sulfamethoxazole) or 48 (ciprofloxacin) hours of antibiotic exposure, at day 2 and 3 PI, respectively (**Fig 1D**). Interestingly, similar numbers of UPEC were present in bladders of antibiotic-treated and control-treated female mice at these timepoints, however bacteria were almost entirely replicating in control-treated mice and almost entirely non-replicating in antibiotic-treated mice (**Fig 1B, D**). There was no significant difference in the percentage of replicating UPEC following treatment with trimethoprim-sulfamethoxazole for 5 days compared to control-treated mice, and most animals in both groups were colonized with predominantly non-replicating UPEC (**Fig 1D**). In male mice, treatment with fosfomycin, ciprofloxacin, or trimethoprim-sulfamethoxazole resulted in a significantly lower percentage of replicating bacteria compared to control groups at each timepoint tested (**Fig 1E**).

### Fosfomycin reduces immune cell infiltration in female mice

Following antibiotic treatment, there was a change in bacterial replication status from replicating to non-replicating UPEC in both sexes. We next wanted to determine where the bacteria were, particularly as immune cells, which take up UPEC, can also drive bacteria toward non-replicating states in other infection settings^20^. To investigate this, we first assessed the cellular immune response in the bladder in control-treated and antibiotic-treated female and male mice by flow cytometry (**Fig 2A**). We infected female and male mice with 10^7^ CFU of UTI89-RFP-kan^R^ and treated one cohort of mice with fosfomycin at 24 hours PI. At 48 hours PI, bladders were processed for flow cytometry and stained with a panel of antibodies to identify resident and infiltrating immune cells. We chose fosfomycin for these experiments as we observed the most consistently low proportions of replicating bacteria after treatment in both sexes (**Fig 1D, E**). Essentially, this finding ensured that bacteria we identified in immune or non-immune cells were very likely to be non-replicating.

**Figure 2.**
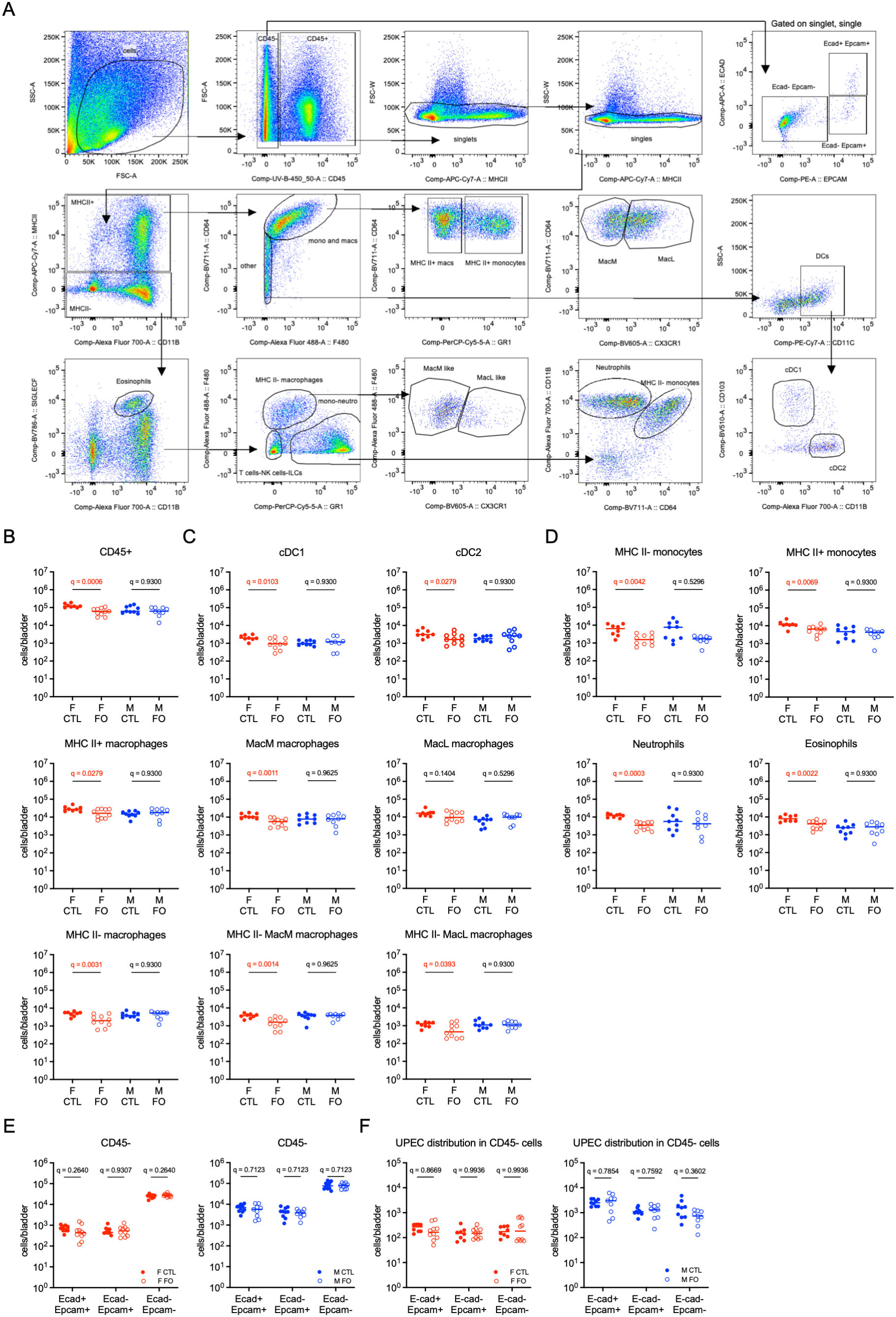
Fosfomycin-treated female mice have fewer infiltrating immune cells. Six-week-old female and male C57BL/6 mice were infected with 10^7^ CFU of UTI89-RFP-kan^R^ and were treated with either water (CTL) or fosfomycin (FO), *per os*, at 24 hours PI. Mice were sacrificed at 48 hours PI and bladders analysed by flow cytometry. (**A**) Gating strategy to identify immune and non-immune cell populations in the bladder. (**B**-**F**) Graphs show total number of (**B**) CD45^+^ immune cells, (**C**) resident cDC1 and cDC2 dendritic cell subsets, MHC II^+^ macrophages, MHC II^+^ MacM and MacL macrophage subsets, MHC II^-^ macrophages, MHC II^-^ MacM and MacL macrophage subsets, (**D**) infiltrating MHC II^-^ monocytes, MHC II^+^ monocytes, neutrophils, and eosinophils, and (**E**) total number of CD45- cells and (**F**) UPEC^+^ CD45^-^ cells by E-cadherin (Ecad) and EpCAM expression. Data are pooled from 2 experiments, n = 4-5 mice per group. Red - female, blue - male, closed circles - control-treated group, open circles - fosfomycin-treated group, each dot is one animal. In **B-D** statistical significance was determined by Mann-Whitney nonparametric tests and corrected for multiple testing to determine *q*-values (FDR adjusted *p-*value). In **E-F** statistical significance determined by multiple non-parametric Mann-Whitney tests for two or more groups. A single female mouse outlier and a single male mouse outlier, identified by a ROUT test were removed before statistical analysis from all graphs. Statistically significant *q*-values (<0.05) are in red, and all comparisons made are shown.

We observed that the total number of CD45^+^ cells, representing all immune cells in the bladder, was significantly lower in treated animals compared to the control group, only in female mice (**Fig 2B**). To understand which immune cell populations were impacted by fosfomycin treatment, we quantified the total number of resident conventional dendritic cell subsets, cDC1 and cDC2; resident MHC II^+^ and MHC II^-^ macrophages; and their subsets, MacM and MacL macrophages^21,22^ (**Fig 2C**). These populations are the first immune cells to encounter bacteria and initiate innate and adaptive immune responses. All resident populations we measured, except for MHC II^+^ MacL macrophages, were reduced in fosfomycin-treated female mice compared to control-treated mice (**Fig 2C**). When we considered myeloid cells that infiltrate the bladder in response to infection, we observed that MHC II^-^ and MHC II^+^ monocytes, representing newly arrived cells and cells undergoing maturation, respectively, neutrophils, and eosinophils were also significantly reduced in fosfomycin-treated female mice compared to control animals (**Fig 2D**). Remarkably, no resident or infiltrating immune cell populations were changed in male fosfomycin-treated mice compared to control-treated male mice (**Fig 2B-D**).

Within the same analyses, we also quantified non-immune cells in control and fosfomycin-treated female and male mice (**Fig 2A**). We observed no differences between fosfomycin-treated and control-treated mice of either sex in the number of CD45^-^ cells based on E-cadherin and EpCAM expression, which are expressed on the urothelium^23,24^, or in the number of these cell populations that contained UPEC (**Fig 2E**-**F**).

### Macrophages take up more bacteria in fosfomycin treated female mice

There was no difference in UPEC-containing CD45^-^ cells between antibiotic-treated and control-treated female and male mice. However, immune cell populations were reduced in fosfomycin-treated female mice. Therefore, we hypothesized that bacterial uptake may be altered specifically in immune cells. As mice were infected with UTI89-RFP-kan^R^ strain, which expresses a red fluorescent protein^25^, we could identify UPEC^+^ immune cells in fosfomycin- and control-treated mice. With one exception, we observed no significant differences in the number of UPEC^+^ immune cells in fosfomycin-treated female mice compared to control animals (**Fig 3A**). The sole exception was in the neutrophil population, in which female mice had significantly fewer UPEC-containing neutrophils compared to the control group (**Fig 3A**). Given that the number of total immune cells were different between female fosfomycin-treated and control mice, we also calculated the proportion of immune cell populations containing UPEC. Interestingly, female MHC II^+^ macrophages and MHC II^+^ monocytes had a higher proportion of UPEC^+^ cells in fosfomycin-treated mice compared to control animals. In the macrophage compartment, this was more apparent in the MacM macrophages, which are more phagocytic compared to MacL macrophages^21^ (**Fig 3B**). MacL macrophages also had a higher proportion of UPEC-containing cells but not to the same magnitude (**Fig 3B**). In male mice, the only difference observed was a significantly lower proportion of UPEC-containing neutrophils in fosfomycin-treated male mice compared to control-treated mice (**Fig 3B**).

**Figure 3.**
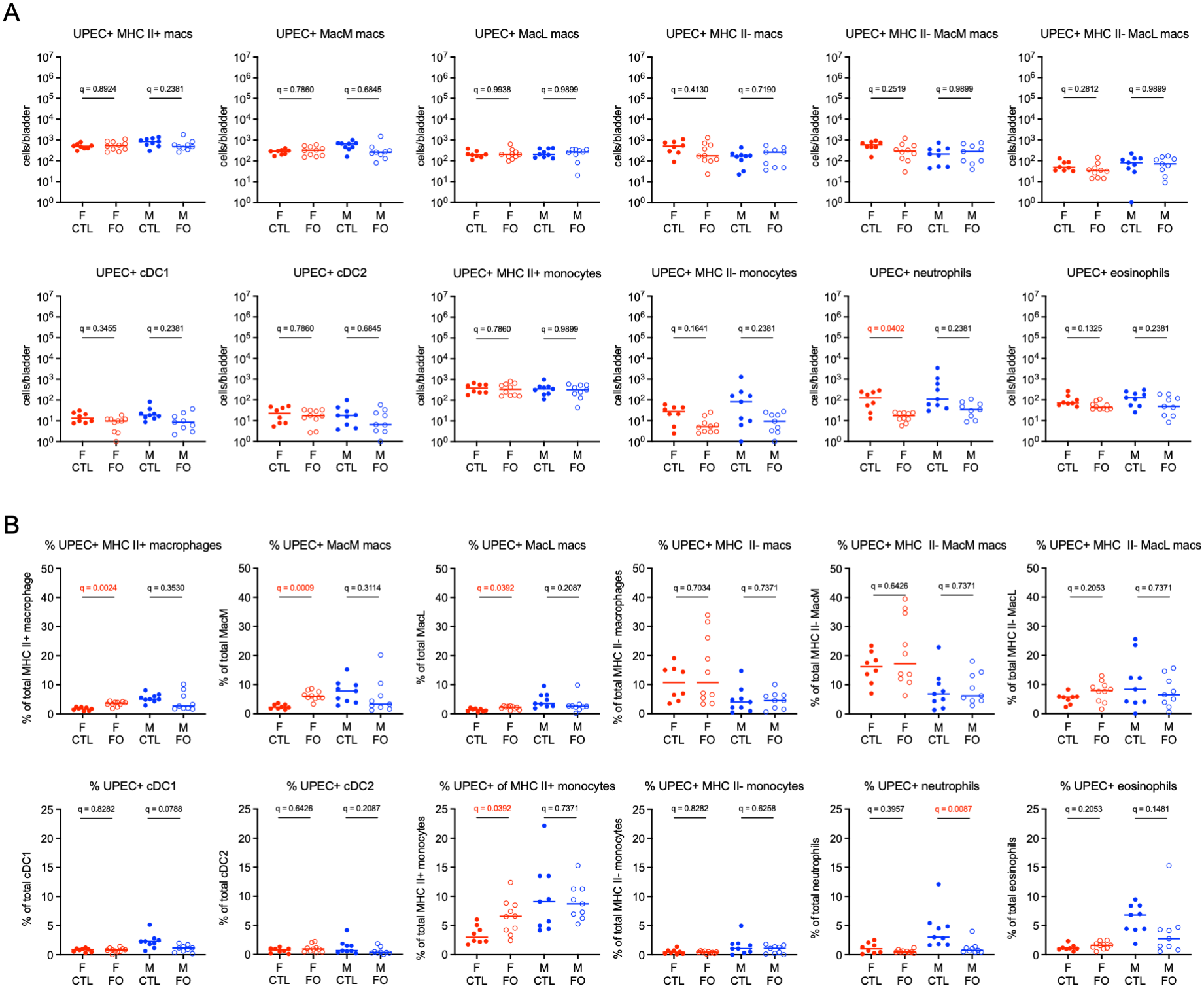
Fosfomycin-treated female macrophages take up more UPEC. Six-week-old female and male C57BL/6 mice were infected with 10^7^ CFU of UTI89-RFP-kan^R^ and were treated with either water (CTL) or fosfomycin (FO), *per os*, at 24 hours PI. Mice were sacrificed at 48 hours PI and bladders analysed by flow cytometry, using the gating strategy shown in **Fig 2A**. Graphs show the (**A**) total number and (**B**) proportion of specified immune cell populations containing UPEC. Data are pooled from 2 experiments, n = 4/5 mice per group. Red - female, blue - male, closed circles - control-treated group, open circles - fosfomycin-treated group, each dot is one animal. Statistical significance was determined by Mann-Whitney nonparametric tests and corrected for multiple testing to determine *q*-values (FDR adjusted *p-*value). A single female mouse outlier and a single male mouse outlier, identified by a ROUT test were removed before statistical analysis from all graphs. Statistically significant *q*-values (<0.05) are in red, and all comparisons made are shown.

### The prostate contributes to chronicity of male UTI following antibiotic intervention

We next wanted to assess the efficacy of antibiotic treatment on bacterial clearance over time. In female mice, we were interested in whether antibiotics had an impact on bacterial clearance, given that fosfomycin appeared to suppress a key immune response, myeloid cell infiltration, while potentially enhancing phagocytosis in monocytes and macrophages. In male mice, we reasoned that the rapid decrease in bacterial burden in antibiotic-treated animals would support improved outcome in males, which do not clear infection naturally^17^. At 24 hours PI, cohorts of female and male mice were treated with antibiotics and resolution of infection was monitored by plating urine samples on agar plates every 2-4 days for three weeks. As we previously reported that female mice treated with fosfomycin or trimethoprim-sulfamethoxazole rapidly clear UPEC compared to control-treated mice with few recurrences^26^, we only tested ciprofloxacin in this study. We observed that female mice treated with ciprofloxacin also cleared their infection significantly faster than control mice. All female mice in the antibiotic-treated cohort were free of bacteriuria for the duration of the experiment with no recurrent events (**Fig 4A**). Initially, in male mice treated with fosfomycin, ciprofloxacin, or trimethoprim-sulfamethoxazole, more than 50% of mice cleared their infection by day 6 PI. However, after this timepoint, most animals recurred and remained infected until the end of the time course (**Fig 4B**).

**Figure 4.**
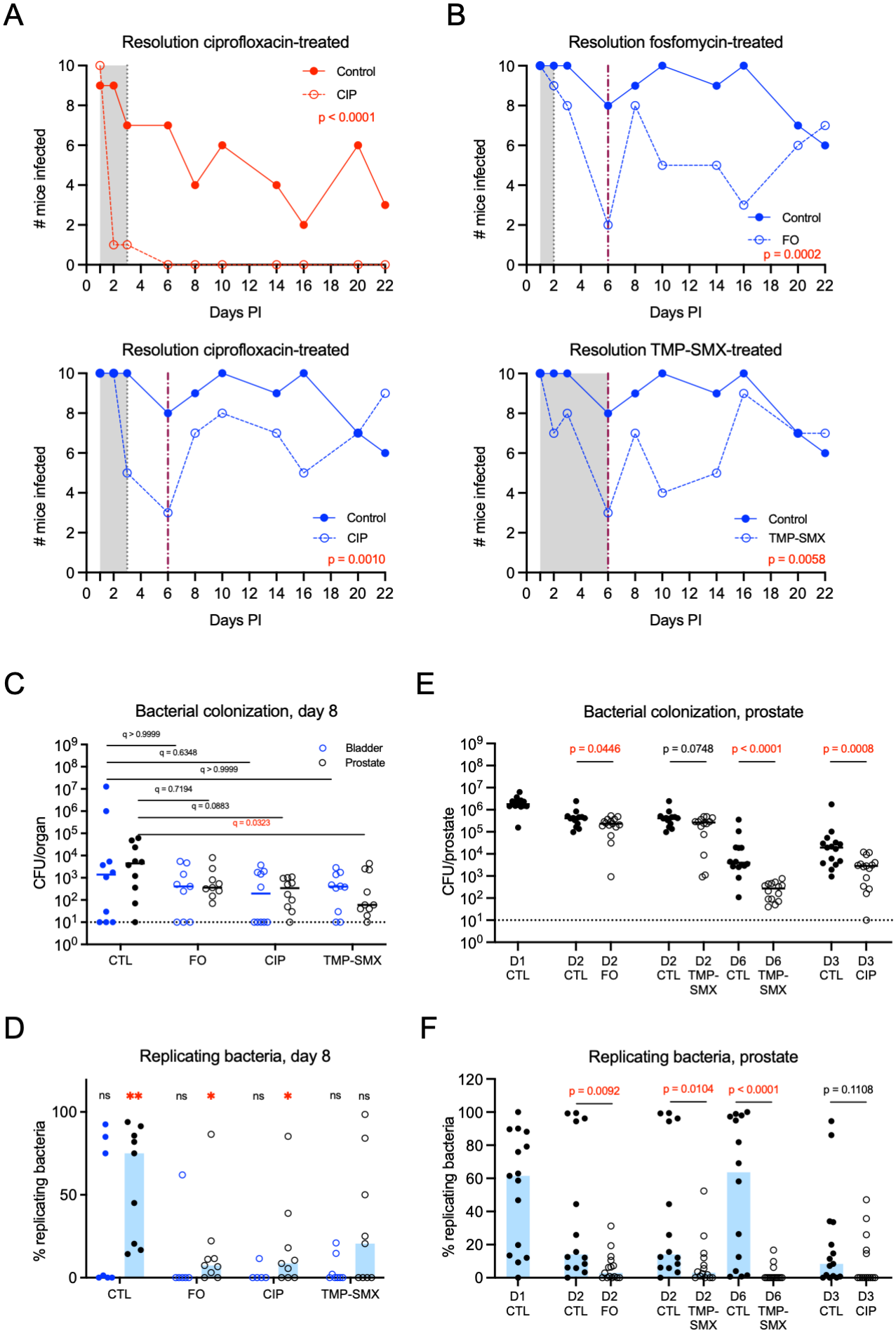
Bacteria in the prostate replicate following antibiotic treatment. (**A**-**B**) Six-week-old female and male mice were infected with 10^7^ CFU of UTI89-RFP-kan^R^ and treated with fosfomycin (FO, male only), ciprofloxacin (CIP, both sexes), or trimethoprim-sulfamethoxazole (TMP-SMX, male only) 24 hours PI as in **Fig 1A** and bacterial presence was monitored in urine. Graphs show the number of infected (**A**) female control- and ciprofloxacin-treated mice and (**B**) male control- and fosfomycin-, ciprofloxacin-, or trimethoprim-sulfamethoxazole-treated mice. (**C**-**F**) Six-week-old male mice were infected with 10^7^ CFU of UTI89-TM and treated 24 hours PI with fosfomycin, ciprofloxacin, or trimethoprim-sulfamethoxazole, as in **Fig 1A**. Control mice received water or PBS in equivalent volumes to antibiotic treatment. Graphs depict (**C**) CFU and (**D**) percentage of replicating bacteria at day 8 PI in bladders and prostates, and (**E**) CFU and (**F**) percentage of replicating bacteria at the indicated timepoints in prostates. In **A**-**B**, data are pooled from 2 experiments, n = 4-5 mice per group. Grey shaded area shows treatment duration for each antibiotic, while maroon dot and dashed lines mark day 6 PI. Statistical significance was determined by a Log rank Mantel-Cox test. In **C** and **D**, data are pooled from 2 experiments, n = 5 mice per group. In **C**, significance was determined by a non-parametric Kruskal Wallis test. In **D**, statistical significance was determined by a one sample T and Wilcoxon signed rank test to determine whether % replicating UPEC was greater than 0, ns = not significant, * = p < 0.05, and ** = p < 0.01. In **E**-**F**, data are pooled from 3 experiments, n = 4-5 mice/group. Statistical significance was determined using a non-parametric Mann-Whitney test. Each dot is one mouse, blue - male bladder, black - prostate, closed circles - control-treated, open circles - antibiotic-treated, lines and bars are medians, and the dotted lines are the LOD. Sterile organs cannot be included in replication graphs. Statistically significant *p* and *q*-values (<0.05) are in red, and all comparisons made are shown.

We hypothesized that recurrent UTI in antibiotic-treated male mice was due to UPEC starting to replicate again in the bladder. To test this idea, we infected male mice with UTI89-TM and treated mice with antibiotics as depicted in **Fig 1A**. We treated mice with ATC on day 8 PI, when most animals were actively infected, and sacrificed them 4 hours later to evaluate UPEC burden and replication status in the bladder. We also assessed UPEC burden and replication status in the prostate, as we reported that UPEC robustly infect the prostate in this model^27^ and they can be non-replicative in this organ^28^. In the bladder, bacterial burden was not different between control- and antibiotic-treated mice in any condition and was only reduced in trimethoprim-sulfamethoxazole-treated mice compared to control mice in the prostate (**Fig 4C**). Contrary to our hypothesis, UPEC isolated from the bladder were almost uniformly non-replicative at day 8 PI in all three antibiotic conditions and control-treated mice (**Fig 4D**). Remarkably, more mice had a significantly higher proportion of replicating UPEC in the prostate in the control- and fosfomycin- and ciprofloxacin-treated groups (**Fig 4D**). Given these results, we assessed the impact of antibiotic treatment on UPEC in the prostate. Antibiotics reduced bacterial burden significantly in nearly all conditions compared to the control-treated groups (**Fig 4E**). In contrast to the bladder, 24 hours of trimethoprim-sulfamethoxazole treatment did not significantly reduce UPEC burden in the prostate (**Fig 4E** compared to **Fig 1C**). Additionally, at D2 PI, while significant, the decrease in bacterial burden induced by fosfomycin was much smaller in magnitude compared to the reduction observed in the bladder (**Fig 4E** compared to **Fig 1C**), highlighting differences in antibiotic efficacy within the urinary tract^18,28^. Similar to our observations in the bladder, in fosfomycin- and trimethoprim-sulfamethoxazole-treated mice, there were significantly fewer replicating UPEC in the prostate compared to control-treated mice (**Fig 4F**). There was no difference in the proportion of replicating UPEC in the prostate of ciprofloxacin-treated mice compared to control mice (**Fig 4F**). These results favour the hypothesis that short courses of antibiotics are less effective against UPEC in the prostate, and once antibiotics are removed, UPEC may recommence division and disseminate from the prostate, to drive recurrent UTI after treatment. Courses of antibiotics longer than 5 days may prevent this from occurring^28^.

### Antibiotics fail to eliminate bacteria in urothelial cell monolayers

The reporter strain we used *in vivo* only distinguishes replicating from non-replicating bacteria. However, mechanisms of tolerance and persistence are more nuanced than whether bacteria are replicating or not. For instance, the reporter strain may not distinguish slowly replicating UPEC, or UPEC with altered growth states, such as filamentation or L-forms, which are also mechanisms of recalcitrance^29–31^. To better understand how antibiotics impact UPEC once they are inside urothelial cells, we used an *in vitro* model^32^, in which infected PD07i male urothelial cell monolayers can be continuously imaged to assess growth of UTI89-GFP after antibiotic treatment. First, to model antibiotic therapy during early exponential bacterial growth, we treated urothelial monolayers that had been infected for 5 hours with fosfomycin, ciprofloxacin, or trimethoprim-sulfamethoxazole. We imaged the urothelial cells every 10 minutes over 14 hours using time lapse fluorescence microscopy. Representative images are shown for each condition at T = 0, 210, 420, 630, and 840 minutes, in which T = 0 is 5 hours PI, when antibiotics were added to the culture (**Fig 5A**). We quantified growth by measuring an increase in GFP area, a surrogate for living or replicating bacteria, specifically within a cell border over 840 minutes in control-treated urothelial cells (**Fig 5B, C**). Interestingly, in control conditions, without antibiotics, UPEC replicated and eventually erupted from the urothelial cell (**Fig 5A**), a phenomenon that is also observed *in vivo*^33^. In antibiotic treatment conditions, the increase in GFP area was significantly lower compared to control-treated urothelial cells (**Fig 5B, C**).

**Figure 5.**
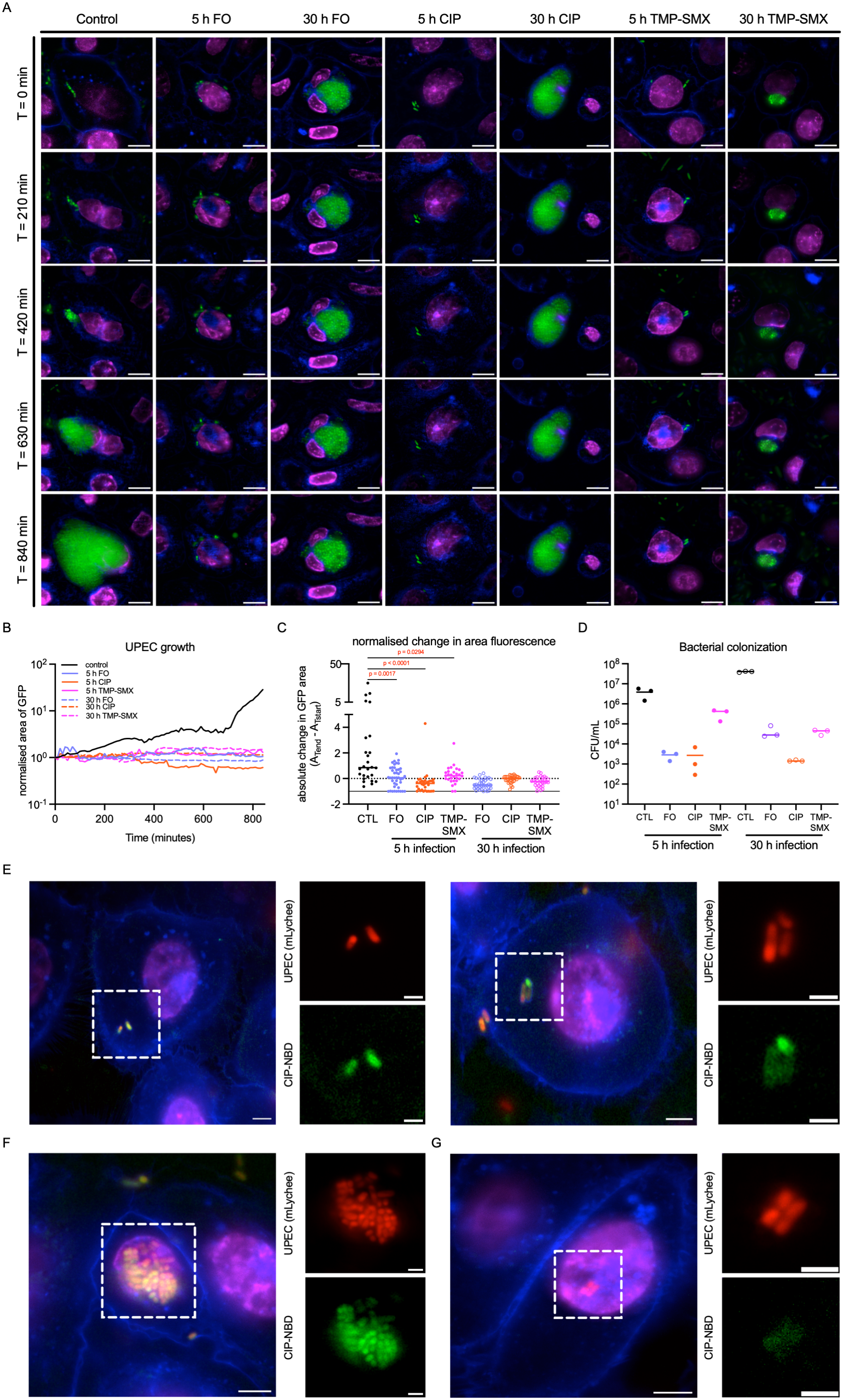
Antibiotics do not eliminate intracellular UPEC. Confluent monolayers of PD07i urothelial cells were infected with UTI89-GFP for either 5 hours or 30 hours and then treated with fosfomycin (FO), ciprofloxacin (CIP), or trimethoprim-sulfamethoxazole (TMP-SMX) and analysed by live imaging for 14 hours from the addition of antibiotics (*i.e.*, 5 hours + 14 hours or 30 hours +14 hours). (**A**) Micrographs are still images from timelapse video of infected urothelial cells in each condition, scale bar = 10 µm. Images are merges of all channels, blue - cell membrane, magenta - nucleus, and green - UPEC. Graphs show the (**B**) normalised mean area of GFP fluorescence over 14 hour timelapse, (**C**) change in area (A_T840min_-A_T0min_) of normalised mean area GFP fluorescence, and (**D**) CFU following 14 hour antibiotic treatment of 5 hour and 30 hour infected urothelial cells. (**E-G**) Images show confluent monolayers of PD07i male urothelial cells infected with UPEC for 5 hours, treated with gentamicin and then ciprofloxacin (CIP)-NBD (2 μg/mL) for 20 mins before imaging. Micrographs show (**E**) CIP-NBD colocalising with a few UPEC, (**F**) ciprofloxacin-NBD colocalising with multiple UPEC, and (**G**) UPEC with no CIP-NBD colocalisation. Images are representative from one replicate, and a total of three replicates were performed. Image on the left is a merge of all fluorescent channels, blue - cell membrane, magenta - nucleus, red - UTI89, and green - cipro-NBD. Scale bar is 5 µm in large images and 2 µm in zoomed fields of view defined by white boxes. In **A**-**G**, data are pooled from 2-8 experiments. In **C**, each dot represents one infected urothelial cell and in **D**, each dot is a dish, purple - FO treated, orange - CIP treated, and pink - TMP-SMX treated, closed circles - treated at 5 hours PI, open circles - treated at 30 hours PI. In **C,** the dotted line at 0 signifies no change in fluorescent area and the solid line at -1 signifies no fluorescence at the experimental end point. Statistical significance was determined by non-parametric Mann-Whitney test. Statistically significant *p*-values (<0.05) are in red, and all comparisons made are shown.

To assess the impact of antibiotics on a more advanced infection, we treated urothelial cells with antibiotics 30 hours after infection. At 30 hours, urothelial cells had many intracellular bacterial colonies, reminiscent of intracellular bacterial communities that develop *in vivo*^34^ (**Fig 5A**). In the 30 hour infection conditions, all antibiotic-treated samples had almost no growth, with area GFP change between zero and -1, indicating a loss of GFP fluorescence (**Fig 5B, C**). We could not compare these samples to a 30 hour control sample as an infection of that length without antibiotics results in urothelial cell death. Despite the 14-hour treatment, using antibiotic concentrations 100 times over the minimum inhibitory concentrations for UTI89, the bacteria that were present at the end of the experiments were still viable, as they were able to grow on agar plates following permeabilization of the urothelial cells (**Fig 5D**). Fewer bacteria were recovered in all antibiotic treatment groups compared to the control samples (**Fig 5D**).

Notably, however, bacteria were not completely eradicated *in vitro*. Thus, we hypothesized that antibiotics may not penetrate the host membrane to reach intracellular UPEC. To test this, we infected urothelial cells for 5 hours with UTI89 expressing mLychee, a red fluorescent protein, and then treated cells with gentamicin to kill extracellular bacteria for 1 hour. Infected urothelial cells were then incubated with a green fluorescent labelled antibiotic, ciprofloxacin-nitrobenzofurazan (NBD)^35^ for 20 minutes and imaged to assess colocalisation with UPEC before antibiotic-mediated killing occurred. We chose ciprofloxacin because it can enter eukaryotic cells^10^ and was the most amenable to fluorescent labelling. We observed that ciprofloxacin-NBD passed through urothelial cell membranes and colocalised with individual intracellular UPEC and large clusters of intracellular UPEC (**Fig 5E, F**). Ciprofloxacin-NBD was not observed in all UPEC-containing urothelial cells, and thus it is possible that the antibiotic had not entered these cells at the time of imaging (**Fig 5G**).

## Discussion

Despite a higher incidence of UTI in women compared to men, both sexes experience treatment failure. In the clinic, it is not always clear what causes treatment failure. Failure may be attributed to antibiotic-resistant uropathogens, or mechanisms of recalcitrance, such as tolerance or persistence, in which sensitive bacteria escape antibiotic killing^7^. Whether these mechanisms contribute differently depending on biological sex is an additional unknown parameter. Using female and male mice, we observed fosfomycin, ciprofloxacin, and trimethoprim-sulfamethoxazole reduced UPEC in the bladder of male mice, while only ciprofloxacin was able to do so in the female mice. In female mice, a robust immune response quickly reduces bacterial burden to levels that reflect bacterial reservoirs^25^. It is possible that antibiotics did not reduce UPEC below that seen in control mice because UPEC are already intracellular, employ mechanisms of tolerance or persistence, or a combination of these protective measures. By contrast, antibiotics did reduce bacterial burden in male mice compared to control animals. We reported that an insufficient innate immune host response in male mice leads to the development of chronic infection and persistently high bacteria burdens that do not spontaneously resolve^17^. Thus, antibiotics were effective in reducing the bacterial burden in male mice that could not be contained by the immune system at early timepoints.

Interestingly, in female mice, innate immune cell populations were significantly reduced after fosfomycin treatment, whereas male immune populations were unaffected. This sex-specific effect may be associated with the anti-inflammatory properties of fosfomycin, potentially through modulation of cytokine production in the bladder and subsequent reduction in immune cell recruitment^36^. In male animals of the mouse strain ddY, exposed to lipopolysaccharide (LPS), fosfomycin significantly reduces serum concentrations of the pro-inflammatory cytokines TNF-α and IL-1β compared to control animals^37^. Leukocytes from healthy men incubated with LPS and treated with fosfomycin for 4 hours have a significant reduction in IL-6, another pro-inflammatory cytokine, and TNF-α compared to LPS only^38^. In the bladder, male mice have poor immune cell infiltration and cytokine expression, so potentially the impact of fosfomycin treatment on inflammation is negligible^17^. Thus, fosfomycin-mediated modulation of inflammatory signalling may be more pronounced on immune cell recruitment in female bladders, whereas its impact in males may be comparatively limited.

Despite differences in immune cell infiltration in female mice following antibiotic treatment, only the numbers of UPEC-containing neutrophils were different between antibiotic-treated and control-treated mice. Neutrophils from peripheral blood of healthy donors treated with fosfomycin have enhanced intra- and extracellular killing of *Staphylococcus aureus* mediated by extracellular traps^39^. Fosfomycin treatment may enhance neutrophil killing of UPEC in male mice, which may explain the significantly lower proportion of UPEC-containing cells in fosfomycin-treated mice compared to control mice. Additionally, we observed a higher proportion of UPEC-containing MHC II^+^ MacM and MacL macrophages and monocytes in female fosfomycin-treated mice compared to control mice. This is particularly interesting since macrophages can function as reservoirs for persister cells in other infection settings, including infections with *Salmonella enterica*, *Mycobacterium tuberculosis, Staphylococcus aureus,* and *Yersiniae*^20^. Current evidence of UPEC persisters in macrophages mainly comes from *in vitro* studies. For instance, CFT073-infected female BALB/c J774 macrophage-like cells, treated with ciprofloxacin and finafloxacin exhibit biphasic killing of bacteria, where there is initial, rapid killing of bacteria and then a second slower kill phase, a characteristic feature of persister cells^7,40^. However, the long-term survival of CFT073 persisters and their ability to cause reinfection following antibiotic treatment remain unclear. In a human background, CFT073 kills approximately 70% of male differentiated THP-1 macrophages within the first 24 hours *in vitro,* and those that survived have relatively few UPEC, with intravacuolar communities of more than six bacteria rarely observed^41^. This contrasts with *Salmonella* and adherent-invasive *E. coli*, which are more effective at colonizing macrophages^41,42^. Thus, while there are differences in UPEC survival between human and mouse cell lines, differences between the sexes, and potential differences between *in vitro* and *in vivo* studies, macrophages are very likely major players in the initiation or support of recalcitrance mechanisms. It is interesting to speculate that antibiotics may indirectly support induction of persister cells, by limiting immune cell infiltration and thus, driving increased macrophage phagocytosis to compensate.

Male mice did not durably clear infection following treatment with any antibiotic, and after 6 days, antibiotic-treated male mice recurred and became chronically infected to the same extent as control-treated mice. These results suggest that the antibiotic schedule we used is insufficient to clear bacteria or overcome antibiotic non-response mechanisms. In female mice, ciprofloxacin cleared UPEC in the urine up to 22 days PI, which is in line with our previous work demonstrating clearance of bacteriuria with fosfomycin and trimethoprim-sulfamethoxazole^26^. After fosfomycin and trimethoprim-sulfamethoxazole treatment, female mice will have spontaneous recurrent events^26^, whereas ciprofloxacin treatment resolved acute UTI with no recurrence in our study. Women treated with fluoroquinolones experience fewer recurrent UTI compared to patients who received other antibiotics^10^. This suggests that ciprofloxacin may be the superior antibiotic approach not only for resolving infection but preventing recurrent UTI. However, in practice this may be challenging as fluoroquinolones have long-lasting side effects that disrupt the microbiota and affect the cardiovascular, neurological, musculoskeletal, and endocrine systems and are reserved for more complicated cases such as systemic UTI, including pyelonephritis^18,43,44^.

One of the challenges of treating UTI is the permeability barrier of the bladder. The urothelium is one of the tightest barriers in the body and this likely impairs efficient penetration of antibiotics from the urine into the tissue^45,46^. However, permeabilisation of bladder tissue still fails to eliminate UPEC and bacteria remaining are non-replicating^9^. This implies that tolerance or persistence contribute to treatment failure in UTI^9,28^. We used an *in vitro* urothelial monolayer to monitor UPEC replication in an infection setting lacking the stratified and highly differentiated structure of an intact bladder, thus reducing these permeability challenges. Similar to that observed *in vivo*, UPEC were not eradicated from urothelial cells, despite ciprofloxacin penetration into urothelial cells, and surviving intracellular bacteria did not replicate or proliferate. Thus, the incomplete elimination we observed *in vivo* may be a compounded effect of antibiotic not reaching the bacteria and the non-replicating state of bacteria in response to treatment. One limitation of this study was that we only investigated bacterial replication in an *in vitro* model of male urothelial cells, as there is no commercially available female urothelial cell line. This caveat is somewhat mitigated by the fact that we did not see any differences in the number of UPEC-containing non-immune cells *in vivo*. However, this would be an important consideration for future investigations to not only better represent the diversity in patients that experience UTI, but to examine whether bacterial replication in response to antibiotics changes in the urothelial cells depending on biological sex.

Overall, our data suggest tolerance or persistence contribute to treatment failure after antibiotic therapy for UTI *in vivo* and *in vitro.* However, it remains unclear whether it is persistence or tolerance or both. Further investigation will be required to determine the mechanisms driving this non-response to antibiotics observed *in vivo* and *in vitro.* This will help better our understanding of whether tolerance and persistence contribute to recurrence and support the development of novel therapeutics and treatment strategies to combat the challenges of chronic and recurrent UTI in women and men.

## Materials and Methods

### Bacterial growth conditions

Bacteria were grown overnight statically at 37°C in either 10 mL of Luria–Bertani (LB) Broth in 100 mL conical flask for mouse experiments or 20 ml in 50 mL conical tubes for *in vitro* experiments, in the presence of appropriate antibiotics.

**Table 1.** UPEC strains used in this study.

| **Strain** | **Plasmid** | **Fluorescence** | **Antibiotic resistance** | **Reference** |
|---|---|---|---|---|
| **UTI89-RFP-kan<sup>R</sup>** | - | RFP | kanamycin | Mora-Bau et al.<sup>25</sup> |
| **UTI89-TM** | - | - | kanamycin | Amoura et al.<sup>9</sup> |
| **UTI89 + pGI5** | pGI5 | msfGFP<sup>CYTO</sup> | spectinomycin | Iosifidis et al.<sup>47</sup> |
| **UTI89 + pNF02** | pNF02 | mLychee | chloramphenicol | Plasmid: (Fraikin et al.<sup>48</sup>)<br>Strain: this study |

The UTI89-TM reporter contains a *cI/cro* operon inserted upstream of lacZ, and a tetA promoter inserted upstream of an additional copy of *cro*. When these bacteria divide in the presence of anhydrotetracycline (ATC), the tetA promoter drives expression of Cro. This expression of Cro represses *cI* and releases suppression of Cro, resulting in LacZ expression^9,49^. Once bacteria have undergone approximately three division cycles, Cro accumulation is sufficient for sustained LacZ expression, even after the removal of ATC. When UTI89-TM is plated on X-gal supplemented indicator plates dividing bacteria appear blue. When bacteria are not replicating, they appear white on X-gal supplemented indicator plates as LacZ expression is inhibited.

### In vivo mouse model

Animal experiments were conducted at the Institut Cochin in accordance with the approval of protocol number APAFIS #34290 and #57670 by SC3–CEEA34–Université de Paris Cité, at Institut Cochin, in the application of the European Directive 2010/63 EU. Six-week-old female and male C57BL/6J mice were anesthetized by intraperitoneal injection of 100 mg/kg ketamine and 12.5 mg/kg xylazine, catheterized transurethrally, and infected with 10^7^ CFU/mL of UTI89-TM (trigger memory) or UTI89-RFP-kan^R^ in 50 μL. Mice were sacrificed 4 hours post intraperitoneal injection of 40 μg/mL of ATC by cervical dislocation after isoflurane inhalation. Bladders were homogenized using a PreCellys tissue homogenizer (Bertin Technologies) in 1mL 1X PBS and lysed using the following cycle: three 30 second rounds of agitation with 10 second pauses at 6000 rpm. Samples were plated to determine CFU/bladder by serial dilution on Mueller Hinton agar supplemented with 60 μg/mL X-gal and 50 μg/mL kanamycin, in the case of infection with UTI89-TM, or LB agar supplemented with 50 μg/mL kanamycin for infections with UTI89-RFP-kan^R^. The limit of detection (LOD) was 10 bacteria per organ and is represented on graphs as a dotted line. All sterile organs are reported at the LOD.

#### Antibiotic treatment in vivo

Female and male mice were treated with a single oral dose of 500 mg/kg of fosfomycin dissolved in water, four intraperitoneal injections of 10 mg/kg of ciprofloxacin diluted in 1X PBS given in the morning and evening for 2 days, or trimethoprim-sulfamethoxazole in the drinking water for up to 5 days (4 g in 500 mL sterile water)^9,26^. Antibiotic treatment was initiated 24 hours post-infection in all experiments. To assess bacterial clearance following antibiotic intervention, six-week-old female mice were infected with UTI89-RFP-kan^R^ and treated with ciprofloxacin at 24 hours PI, while male mice were infected with UTI89-RFP-kan^R^ and treated with fosfomycin, ciprofloxacin, or trimethoprim-sulfamethoxazole. Urine was collected from mice every 2-4 days over a 22 day period and plated on LB agar plates supplemented with 50 μg/mL kanamycin to determine the presence or absence of bacteria. All animals having abnormal kidneys at the time of sacrifice were excluded from all analyses, as decided prior to experimentation.

### Flow cytometry

Bladders were removed at indicated timepoints and prepared as previously described^16,25^. Briefly, collected bladders were minced and digested in 0.34 U/mL liberase in 1X PBS for 1 hour at 37 ℃, and manually agitated every 15 minutes. After digestion, samples were passed through a Miltenyi 100 μm filter and washed in FACS buffer (2% fetal bovine serum and 0.2mM EDTA in 1X PBS). Samples were centrifuged at 1200 rpm and resuspended in Rat anti-mouse CD16/CD32 Fc block (Waters Biosciences), immunostained in pre-determined antibody cocktails, and fixed in 4% paraformaldehyde. Samples were run on a BD LSR Fortessa (Waters Biosciences) with DIVA software version v9.7. Data were analysed using FlowJo™ v10.10.0 Software (Waters Biosciences).

**Table 2.** Antibodies used for flow cytometry.

| **Antibody** | **Fluorophore** | **Clone** | **Source** | **Identifier** |
|---|---|---|---|---|
| **Anti-mouse CD45** | BUV395 | I3/2.3 | Waters Biosciences | cat # 597451 |
| **Anti-mouse F480** | AF488 | CI:A3-1 | Waters Biosciences | cat # MCA497A488 |
| **Anti-mouse CD11b** | AF700 | M1/70 | Waters Biosciences | cat # 557960 |
| **Anti-mouse GR1** | PerCP-Cy5.5 | RB6-8C5 | Waters Biosciences | cat # 552093 |
| **Anti-mouse I-A/I-E (MHC II)** | APCCy7 | M5/114.15.2 | Invitrogen | cat # 47-5321-82 |
| **Anti-mouse CD64** | BV711 | X54-5/7.1 | Waters Biosciences | cat # 161013 |
| **Anti-mouse CD11c** | PE-Cy7 | N418 | Waters Biosciences | cat # 145408 |
| **Anti-mouse CD103** | BV510 | M290 | Waters Biosciences | cat # 563087 |
| **Anti-mouse SiglecF** | BUV786 | E50-2440 | Waters Biosciences | cat # 740956 |
| **Anti-mouse CX3CR1** | BV605 | SA011F11 | Biolegend | cat # 149027 |
| **Anti-mouse CD324 (E-cadherin)** | APC | DECMA-1 | Biolegend | cat # 752479 |
| **Anti-mouse CD326 (EpCAM)** | PE | G8.8 | Waters Biosciences | cat # 563477 |

### In vitro bladder dish model

The *in vitro* infection model was used as previously described^50^. Briefly, cell cultures of the immortalized male human bladder urothelial cell line PD07i^51^ were routinely maintained in EpiLife media (Gibco) containing 1% human keratinocyte growth supplement (HKGS), at 37°C with 5% CO_2_, to 80% confluency. For infections, cells were seeded in 35 mm glass-bottom petri-dishes (IBIDI, #1.5H glass, Cat. No:81158) and grown to confluency. Glass bottom petri-dishes (μ-dish 35 mm, high, #1.5H Glass: [170 µm +/-5 µm], IBIDI), seeded with PD07i urothelial cells, were infected with UTI89+pG15(GFP) or UTI89+pNF02(mLychee) resuspended in 1X PBS at an MOI 100, corresponding to 10^7^ CFU. Dishes were centrifuged at 500 rpm for 3 minutes, followed by incubation for 15 minutes at 37℃ and 5% CO_2_ with orbital agitation at 50 rpm. PBS containing bacteria was removed and pre-warmed EpiLife media was supplemented. Dishes were incubated for an additional 5 hours and following incubation, media was removed and dishes were washed once with 1X PBS. For control dishes, 30-hour infection dishes, and dishes for experiments with ciprofloxacin-NBD^35^, were treated at 5 hours PI for 1 hour with 100ug/mL of gentamicin to kill extracellular bacteria and prevent overgrowth during imaging. Cell nuclei were stained with SYTO™ Deep Red Nucleic Acid Stain (Invitrogen) and membranes were stained with CellBrite Steady Membrane 405 (Biotium) in 100 μL pre-warmed EpiLife for 45 minutes. After staining, the dishes were washed three times with 1X PBS, and cells were supplemented with 2 mL pre-warmed EpiLife containing either fosfomycin (700 μg/mL), trimethoprim (100 μg/mL)/sulfamethoxazole (66 μg/mL), or ciprofloxacin (2 μg/mL), as described^10^. Imaging was performed at 5 hours and 30 hours PI. To enumerate CFU following antibiotic treatment, dishes were washed five times with 1X PBS to remove antibiotics and treated with 1% Triton for 10 minutes. Supernatant was collected, serially diluted, and plated on LB containing 50 µg/mL of spectinomycin for infections with UTI89+pGI5. In experiments using ciprofloxacin-NBD, urothelial cells were infected with UTI89 expressing mLychee since the antibiotic fluoresces green. Infected urothelial cells were treated with 2 μg/mL of ciprofloxacin-NBD for 20 minutes and imaged at this timepoint.

### Imaging

For live cell microscopy, glass-bottom petri dishes were imaged on a Nikon N-STORM v5 TiE2 (with NIS v.5.30) microscope in TIRF mode using HILO illumination, with a 100 × 1.49 NA oil objective equipped with a stage top environmental chamber to maintain temperature at 37℃ and CO_2_ at 5%. The use of HILO illumination (in TIRF mode) was used to optimize imaging of intracellular bacteria, as light does not penetrate deeper into the sample excluding background from any UPEC that may be extracellular^52^. The lasers 405 nm, 488 nm, 561 nm, and 647 nm were used to excite fluorescent probes (405: CellBrite Steady Membrane dye 405, 488: bacterially expressed GFP or ciprofloxacin-NBD, 561: bacterially expressed mLychee, 647: SYTO™ Deep Red Nucleic Acid Stain). Fluorescence was captured through high signal to noise emission filter sets for DAPI (excitation: 356/30, dichroic mirror: 409, emission: 447/60), FITC (excitation: 466/60, dichroic mirror: 495, emission: 525/50), mCherry (excitation: 562/40, dichroic mirror: 593, emission: 641/75), and ‘Normal STORM (647)’ (excitation: 618/50, dichroic mirror: 652, emission 698/70). Images were acquired using a sCMOS Flash 4.0 v3 (Hamamatsu) camera with acquisition times between 80 and 120 ms, with a total image size of 2048 x 2048 pixels (xy pixel size = 65 nm). Images were acquired every 10 minutes for 14 hours.

### Image analysis

Raw microscopy time lapse videos were processed and analysed in ImageJ/Fiji. Background subtraction in the membrane channel was done using a rolling ball radius of 50 and for the bacteria channel, a rolling ball radius of 25 was used to remove background fluorescence. To measure the growth of bacteria over time inside a urothelial cell, a threshold was created on the bacteria to detect the fluorescent signal using the default auto-threshold algorithm in Fiji. The membrane of urothelial cells with intracellular bacteria was traced manually using the freehand selection at each time point to determine the region of interest to measure the area of bacterial fluorescence detected. Bacterial area of fluorescence was normalized to the area at time 0. To determine the change in fluorescence, the area of GFP fluorescence at the start of the treatment (0 mins) was subtracted from the time at the end of treatment (840 mins). In some scenarios, infected cells burst before 840 minutes and, therefore, the burst of the urothelial cell was used as the end of treatment time.

### Statistics

Statistical analysis was performed in GraphPad Prism 10 version 10.2.3 for Mac OS X. Graphs depict medians and statistical significance was determined using the non-parametric Mann-Whitney test to compare two groups of unpaired samples. To correct for multiple testing, the false discovery rate (FDR) approach was used. A one sample t and Wilcoxon test was used to determine whether the sample median differed significantly from the hypothesized reference value of 0. A non-parametric Kruskal-Wallis was used to compare three or more groups.

### Declaration of AI use

During the preparation of this manuscript, the authors used Claude Sonnet 5.5 (Anthropic; accessed via claude.ai, December 2026) to check typographical errors, grammar and language, to check consistency among the text, figures and data, and to identify potential limitations. The tool was not used to generate or analyse data, or to formulate hypotheses. The authors reviewed and edited all AI-assisted output and take full responsibility for the content and integrity of the published work.

**Table 3.** Reagents used in this study.

| **Reagent** | **Source** | **Identifier** |
|---|---|---|
| Anhydrotetracycline (ATC) | Merck | cat # 94664 |
| Brilliant stain buffer | Waters Biosciences | cat # 563794 |
| Ciprofloxacin hydrochloride | MP Biomedicals | cat # 199020 |
| Countbright absolute counting beads | Thermo Fisher Scientific | cat # C36995 |
| Defined Trypsin Inhibitor (DTI) | Gibco | cat # R007100 |
| EDTA | Sigma-Aldrich | cat # E7889 |
| EpiLife | Gibco | cat # MEPI500CA |
| Fetal Bovine Serum | Corning | cat # 35-079-CV |
| Fosfomycin trometamol | Sandoz | - |
| Human Keratinocyte Growth Supplement (HKGS) | Gibco | cat # S0015 |
| Kanamycin | Fisher Scientific | cat # 11578676 |
| Luria–Bertani Broth | Athena Enzyme Systems | cat # 0103 |
| Mueller Hinton Agar | Bio-Rad | cat # 64884 |
| Paraformaldehyde (PFA) | EMS | cat # 15714-S |
| Precellys tubes | Bertin Technologies | cat # P000911-LYSK1-A.0 |
| Trimethoprim-sulfamethoxazole (Avemix nº 150) | Vetoquinol | - |
| Trypsin-EDTA | Gibco, Life Technologies, USA | cat # 15400054 |
| Ultracomp ebeads plus compensation beads | Thermo Fisher Scientific | cat # 01-3333-42 |
| X-gal | Fisher Scientific | cat # R0941 |

## Author contributions

Conceptualisation: AC, IEM, BS, and MAI; experimentation: AC, LC, JG, HS, LRF, BS; analysis: AC, LC, JG, HS, LRF, BS, and MAI; interpretation: AC, LC, JG, HS, LRF, AA, IEM, BS, and MAI; writing of the original draft: AC; revising of drafts: AC, LC, JG, HS, LRF, AA, IEM, BS, and MAI; funding: BS and MAI; supervision: BS and MAI.

## Acknowledgements

We are grateful to Dr. Rhia Stone and Prof. Mark Blaskovich from the University of Queensland for providing the fluorescent ciprofloxacin-NBD. We are also very grateful to Dr Hannah J. Brown for her help with image analysis. We would like to thank Christian Lesterlin for kindly gifting the plasmid pNF02-mLychee (Addgene plasmid #219400; RRID: ADDgene_219400). We would like to acknowledge the CyBio core facility at Institut Cochin for providing the support and equipment to perform the flow cytometry experiments presented in this study. We would like to acknowledge the Microbial Imaging Facility in the Faculty of Science at the University of Technology Sydney for the support of the Nikon N-STORM microscopes.

## Funding

AC and LC are supported by an Australian Government Research Training Program Stipend; LRF was supported by a stipend from the Pasteur-Paris University (PPU) International PhD Program; IEM is supported by Agence Nationale de la Recherche under the Programme d’Investissements d’Avenir priority research program on antibiotic resistance, reference ANR20-PAMR-0001 and Agence Nationale de la Recherche ANR-24-CE35-4616-01. Work contributing to this manuscript was supported by funding to BS from the Australian Research Council (ARC) through a Future Fellowship (FT230100062) and MAI from the *Agence Nationale de la Recherche* (ANR) (https://doi.org/10.67599/ANR-20-PAMR-0001, https://doi.org/10.67599/ANR-21-CE15-0006, https://doi.org/10.67599/ANR-22-CE15-0022). Funding from the PHC FASIC Franco-Australian Hubert Curien Program to BS and MAI (N°51454QK), implemented jointly by the Ministry of Europe and Foreign Affairs (MEAE) and the Ministry of Higher Education and Research (MESR) in France, and by research partners in Australia supported the research collaboration between France and Australia. For the purpose of open access, a CC-BY public copyright license has been applied by the authors to the present document and will be applied to all subsequent versions up to the Author Accepted Manuscript arising from this submission, in accordance with the grant’s open access conditions.

## Competing Interests

The authors declare no competing interests.

## Data availability

All processed/analysed data generated during this study are included in this published article. Raw data files are available upon reasonable request.

## Notes

### Competing Interest Statement

The authors have declared no competing interest.

